# Nuclear genome assembly and comparative genomics of *Tetraedron caudatum* (Hydrodictyaceae, Chlorophyceae)

**DOI:** 10.64898/2026.12.11.773318

**Authors:** Yueyang Xiao, Qichao Liu, Meihan Liu, Zijian Le, Xiayi Chen, Sibo Wang, Michael Melkonian, Hongli Wang

## Abstract

*Tetraedron caudatum* (Sphaeropleales, Chlorophyceae) is a unicellular freshwater green alga of the Hydrodictyaceae, a family encompassing diverse cellular and coenobial morphologies. We present the first draft nuclear genome assembly of *T. caudatum* SAG 23.81, generated using Oxford Nanopore and Illumina sequencing. The 154,078,621 bp assembly comprises 89 contigs, with a contig N50 of 3.08 Mb. This genome provides a reference for comparative genomic, phylogenetic, and evolutionary studies of Hydrodictyaceae.

## Introduction

Sphaeropleales is an order of green algae within the Chlorophyceae that includes morphologically diverse families such as Hydrodictyaceae and Scenedesmaceae (Krienitz and Bock 2012; Fučíková et al. 2019). Hydrodictyaceae exhibits considerable morphological diversity, including the flat, plate-like coenobia of *Pediastrum*, the tubular, net-like coenobia of *Hydrodictyon*, and the radial arrangement of cells in *Sorastrum* (Buchheim et al. 2005). Molecular phylogenies have provided a framework for interpreting this morphological diversity (McManus and Lewis 2005). Analyses of ribosomal DNA and phylogenies based on broader taxon sampling have revealed non-monophyletic groups within traditional morphology-based classifications, leading to revisions of the family’s classification (Buchheim et al. 2005; McManus and Lewis 2011). Morphometric and cell-wall ultrastructural comparisons among lineages of *Pediastrum duplex* further supported the establishment of the genus *Lacunastrum* (McManus et al. 2011).

Molecular investigations of Sphaeropleales subsequently incorporated organellar genomes, providing additional sequence data for phylogenetic inference and comparisons of genome architecture (Fučíková et al. 2016). Within Hydrodictyaceae, chloroplast genome studies of *Hydrodictyon reticulatum* and *Pediastrum duplex*, together with broader organellar phylogenomic analyses, refined relationships within the family and documented variation in organellar genome structure (McManus et al. 2018). More recently, morphological, ultrastructural, and chloroplast genomic analyses of *Euastropsis richteri* placed this previously poorly represented taxon in a phylogenetic context and supported its sister relationship with *Stauridium tetras* (McManus et al. 2025).

*Tetraedron caudatum* (Corda) Hansgirg, 1888, is a unicellular member of Hydrodictyaceae. Its cells are typically flattened and polygonal, with spine-like projections at the corners and straight to slightly concave margins, distinguishing it morphologically from coenobial members of the family (Ramos et al. 2016). *T. caudatum* has been recorded in freshwater habitats across different geographical regions, and its morphology, distribution, and phylogenetic placement have been examined in previous studies (Buchheim et al. 2005; Ramos et al. 2016; Santos and Nogueira 2025). Beyond taxonomy, *T. caudatum* has attracted interest in physiological and biotechnological research. Nezbrytska and Kureyshevich (2015) investigated growth and photosynthetic pigment responses to temperature variation. Duong et al. (2015) characterized growth, protein content, and fatty acid composition in strain NT5 in the context of microalgal biomass production and potential applications. Hodač et al. (2025) subsequently included *T. caudatum* SAG 23.81 in a microscopy-based study of automated cross-dataset phytoplankton classification.

Nuclear genomes are now available for several genera of Sphaeropleales. The genome of *Monoraphidium neglectum* enabled reconstruction of lipid metabolic pathways relevant to its biotechnological potential (Bogen et al. 2013). Comparative analysis of *Raphidocelis subcapitata* and other Sphaeropleales genomes revealed variation in genome size and gene content, as reported by Suzuki et al. (2018). Draft genomes of *Desmodesmus costato-granulatus* SAG 18.81 and *Hariotina reticulata* SAG 8.81 were subsequently reported by Wang et al. (2019) and Xu et al. (2019), respectively. More extensive genomic sampling has also enabled comparisons of phylogenetic relationships and gene family composition across the order, as shown by Xiong et al. (2025). Nonetheless, nuclear genomic resources remain scarce for Hydrodictyaceae: before the present study, *Pseudopediastrum boryanum* was the only member of the family with a published nuclear genome (Allen et al. 2024). This limited sampling has constrained genomic comparisons across the family’s diverse morphological forms.

Here, we report the first nuclear genome assembly and annotation of *Tetraedron caudatum* SAG 23.81, based on Oxford Nanopore long reads and Illumina short reads. We describe its repetitive sequence landscape, protein-coding gene structures, and predicted gene functions. Phylogenetic and comparative genomic analyses were conducted to determine the phylogenetic placement of *Tetraedron caudatum* among representative green algae, characterize shared and species-specific gene families within a set of closely related Sphaeropleales species, and compare orthogroup composition between Sphaeropleales and Chlamydomonadales.

## Results

The genome size of *Tetraedron caudatum* ( Fig. 1A) was estimated to be 131.68 Mb based on k-mer analysis (k = 31) of Illumina sequencing reads (Fig. 1B). Oxford Nanopore Technologies (ONT) long reads were then assembled using NextDenovo, followed by sequence polishing with NextPolish using Illumina short reads. The final nuclear genome assembly spans 154.08 Mb across 89 contigs, with a contig N50 of 3.08 Mb (Table 1). The GC-depth plot revealed no distinct anomalous clusters, indicating no obvious signs of contamination in the genome assembly (Fig. 1D). Primary mapping rates to the final assembly were 99.11% for Illumina reads and 99.16% for ONT reads, indicating high concordance between the assembly and the sequencing data.

**Figure 1.**
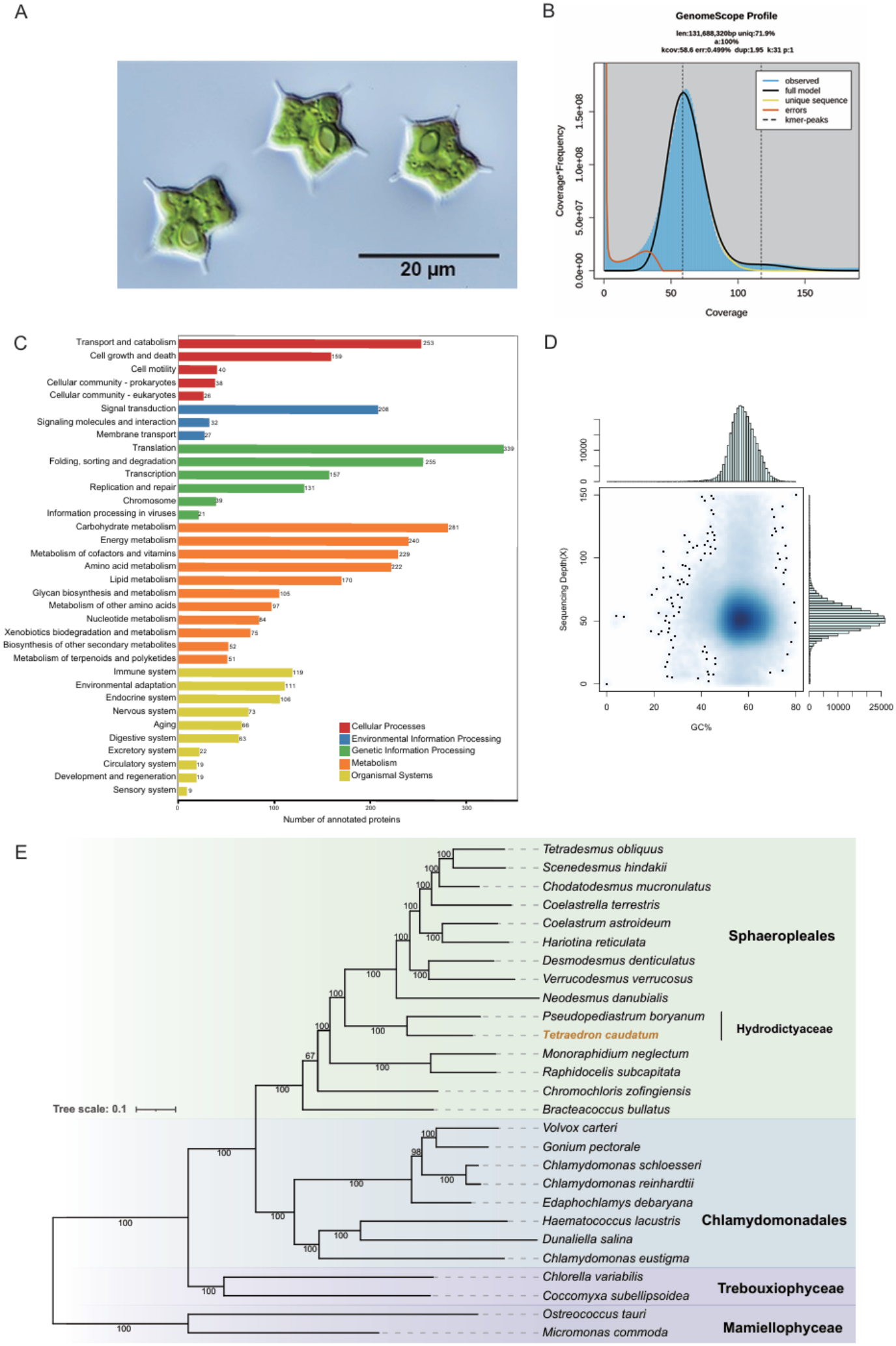
Genome characteristics, functional annotation, and phylogenetic placement of *Tetraedron caudatum* SAG 23.81. (A) Light micrograph (Nomarski Interference) of *T. caudatum*. Cells pentagonal with spines, and a single prominent pyrenoid (B) the k-mer frequence distribution (C) KEGG functional classification of predicted protein-coding genes. Horizontal bars indicate the number of annotated proteins assigned to each functional category. (D) the GC-depth of the assembled genome. The x-axis and top histogram distribution represent the GC content, while the y-axis and right histogram distribution represent the average sequencing depth (window size = 500 bp). (E) The phylogenetic tree was constructed by using the maximum-likelihood method in RAxML based on a concatenated sequence alignment of 370 near-single-copy genes (numbers on branches refer to % bootstrap values; in total 500 bootstrap iterations). *T. caudatum* is highlighted in orange, and major taxonomic groups are indicated.

**Table 1.** Summary of genome assembly and annotation features of *Tetraedron caudatum*.

| Features | *Tetraedron caudatum* |
|---|---|
| Genome assembly size (bp) | 154,078,621 |
| Number of contigs | 89 |
| Contig N50 (bp) | 3,083,638 |
| G+C content (%) | 57.81 |
| Genome BUSCO completeness (%) | 95.0 |
| Protein BUSCO completeness (%) | 92.1 |
| Number of protein-coding genes | 13,407 |
| Average gene length (bp) | 3,316.50 |
| Average CDS length (bp) | 1,266.48 |
| Total repeat-annotation coverage (bp) | 62,108,987 |
| Repeat-annotation coverage (%) | 40.31 |

BUSCO (Benchmarking Universal Single-Copy Orthologs) analysis using the chlorophyta_odb10 dataset (n = 1,519) recovered 95.0% complete BUSCOs in the *Tetraedron caudatum* assembly, including 94.1% single-copy and 0.9% duplicated BUSCOs. For comparison, the *Pseudopediastrum boryanum* assembly contained 94.1% complete BUSCOs (92.8% single-copy and 1.3% duplicated). These results indicate high conserved-gene completeness in the *T. caudatum* assembly.

Repetitive elements accounted for 40.31% of the genome (Table 1; Table S3A). Among the identified repeats, long interspersed nuclear elements (LINEs) accounted for 22,653,907 bp (14.70%), followed by long terminal repeat (LTR) retrotransposons at 13,423,550 bp (8.71%). DNA transposons covered 3,013,863 bp (1.96%). Tandem repeats, identified using TRF, spanned 17,931,331 bp (11.64%). Within the LTR category, Gypsy- and Copia-annotated sequences accounted for 6,792,348 bp (4.41%) and 1,837,499 bp (1.19%), respectively (Table S3B).

After repeat masking, BRAKER4 was used to predict 13,407 protein-coding genes by integrating transcriptomic and homologous protein evidence. Of these, 2,997 (22.35%) were single-exon genes. The mean gene length was 3,316.50 bp, the mean coding sequence (CDS) length 1,266.48 bp, and the mean predicted protein length was 422.16 amino acids. Gene models contained an average of 5.01 exons and 4.01 introns per gene, with mean exon and intron lengths of 253.61 and 511.03 bp, respectively (Table 1). A total of 11,417 genes (85.16%) were supported by at least one source of RNA-seq or homologous protein evidence, indicating external support for most predicted gene models. The predicted proteome showed a BUSCO completeness of 92.1% (single = 90.7%, duplicated = 1.4%), using the chlorophyta_odb10 reference set (n = 1519).

Functional annotation of the 13,407 predicted protein-coding genes identified 6,699 genes (49.97%) with matches in Swiss-Prot, 11,644 (86.85%) with InterProScan signatures, 7,060 (52.66%) with Gene Ontology (GO) annotations, and 3,879 (28.93%) with KEGG (Kyoto Encyclopedia of Genes and Genomes) annotations. In total, 11,663 genes (86.99%) were annotated by at least one of these resources, including 3,451 (25.74%) annotated by all four. InterProScan identified 9,017 distinct InterPro entries and 3,607 GO terms. The most frequently represented InterPro entries were the P-loop-containing nucleoside triphosphate hydrolase superfamily (IPR027417; 486 proteins), leucine-rich repeat domain superfamily (IPR032675; 477), protein kinase-like domain superfamily (IPR011009; 261), protein kinase domain (IPR000719; 232), and ankyrin repeat-containing domain superfamily (IPR036770; 219). Additional annotated features included NAD(P)-binding domains, S-adenosyl-L-methionine-dependent methyltransferase domains, and WD40 repeats.

KEGG level-2 functional classification assigned 339 proteins to translation, 255 to folding, sorting and degradation, 253 to transport and catabolism, and 208 to signal transduction (Fig. 1C). Among metabolic categories, carbohydrate metabolism, energy metabolism, metabolism of cofactors and vitamins, and amino acid metabolism contained 281, 240, 229, and 222 annotated proteins, respectively.

Phylogenomic analysis of 27 green algal species representing Sphaeropleales, Chlamydomonadales, and additional lineages was based on 370 near-single-copy orthogroups identified by OrthoFinder, with no more than one species absent per orthogroup. The resulting tree placed *Tetraedron caudatum* within Sphaeropleales (Chlorophyceae, Chlorophyta) and recovered it as sister to *Pseudopediastrum boryanum* with 100% bootstrap support (Fig. 1E).

Gene family evolution was reconstructed for the 27 species using COUNT (Fig. 2A). Along the *Tetraedron caudatum* lineage, 534 gene family gains, 863 losses, 218 expansions, and 239 contractions were inferred relative to its ancestral node. The corresponding values for its sister lineage, *Pseudopediastrum boryanum*, were 1,092 gains, 328 losses, 1,213 expansions, and 74 contractions. Thus, fewer gains and expansions but more losses and contractions were inferred for *T. caudatum* than for *P. boryanum*, indicating contrasting patterns of gene family change in the two lineages.

**Figure 2.**
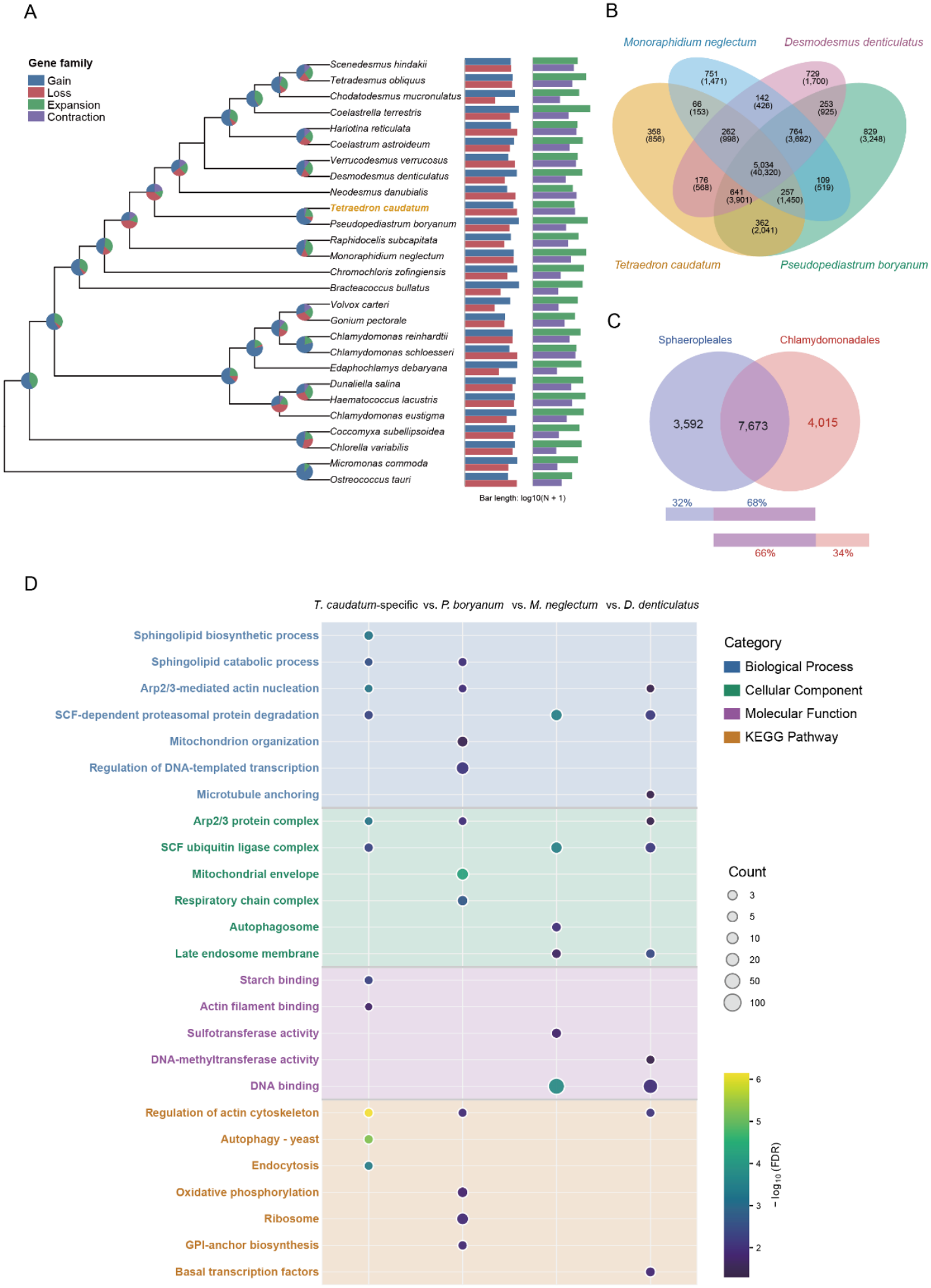
Gene family evolution, comparative genomic analysis, and functional enrichment of *T. caudatum*. (A) Gene family evolution inferred using Wagner parsimony. Pie charts at internal nodes and horizontal bars along terminal branches represent inferred gene family gains, losses, expansions, and contractions. Bar lengths are scaled as log₁₀(N + 1). (B) Venn diagram showing unique and shared orthogroups among *T. caudatum*, *Pseudopediastrum boryanum*, *Monoraphidium neglectum*, and *Desmodesmus denticulatus*. Numbers indicate orthogroup counts, with the corresponding numbers of genes shown in parentheses. (C) Comparison of orthogroup composition between five representative species of Sphaeropleales and five of Chlamydomonadales. The Venn diagram shows orthogroups shared between the two groups and those detected exclusively in either group within the sampled species. Horizontal bars indicate the proportions of shared and group-specific orthogroups within each group. (D) GO and KEGG enrichment analysis of *T. caudatum* genes identified from four-species and pairwise comparisons. Dot size represents the number of genes associated with each term or pathway, and dot color indicates enrichment significance (−log₁₀ FDR). Background shading distinguishes GO biological process, cellular component, and molecular function categories from KEGG pathways.

Orthogroup composition was compared among *Tetraedron caudatum*, *Pseudopediastrum boryanum*, *Monoraphidium neglectum*, and *Desmodesmus denticulatus*. The four species shared 5,034 orthogroups containing 40,320 genes in total. Within this comparison, 358 orthogroups comprising 856 genes were found only in *T. caudatum* (Fig. 2B). GO and KEGG enrichment analyses of these 856 genes identified 56 significant GO terms (FDR < 0.05), including sphingolipid biosynthetic and catabolic processes, Arp2/3 complex-mediated actin nucleation, and SCF-dependent proteasomal ubiquitin-dependent protein catabolic processes (Fig. 2D). Twelve KEGG pathways were significantly enriched, including regulation of actin cytoskeleton, autophagy - yeast, and endocytosis, in agreement with the cytoskeleton-associated functions identified by GO enrichment.

Pairwise orthogroup comparisons identified 1,508, 3,165, and 2,157 *T. caudatum* genes belonging to orthogroups not detected in *Pseudopediastrum boryanum*, *Monoraphidium neglectum*, and *Desmodesmus denticulatus*, respectively (Fig. 2B). In the comparison with *P. boryanum*, 38 GO terms were significantly enriched, including terms associated with the mitochondrial membrane, respiratory chain complex, and transcriptional regulation. Thirteen KEGG pathways were enriched, including oxidative phosphorylation, ribosome, and GPI-anchor biosynthesis (Fig. 2D). The comparison with *M. neglectum* yielded 11 enriched GO terms, including SCF ubiquitin ligase complex, autophagosome, and endosome membrane, and seven enriched KEGG pathways. Relative to *D. denticulatus*, 15 GO terms were enriched, including SCF-dependent protein degradation, endosome membrane, DNA binding, and actin cytoskeleton-related functions, together with 17 KEGG pathways, among them basal transcription factors and regulation of actin cytoskeleton.

To place these comparisons in a broader context, we examined orthogroup distributions across five representative Sphaeropleales and five Chlamydomonadales species (see Materials and Methods). The ten species collectively contained 15,280 orthogroups, of which 7,673 (50.2%) were detected in both orders (Fig. 2C). Among the sampled taxa, 3,592 orthogroups (23.5%) occurred only in Sphaeropleales and 4,015 (26.3%) only in Chlamydomonadales. Shared orthogroups accounted for 68.1% of those detected in the sampled Sphaeropleales and 65.7% in the sampled Chlamydomonadales, indicating substantial overlap alongside differences in orthogroup composition.

## Discussion

The nuclear genome of *Tetraedron caudatum* SAG 23.81 expands the limited genomic resources available for Hydrodictyaceae. Previous studies of this family have relied largely on ribosomal DNA and organellar sequences to investigate phylogenetic relationships and morphology-based classification (Buchheim et al. 2005; McManus and Lewis 2011; McManus et al. 2018). Although nuclear genomes have been reported for several Sphaeropleales, *Pseudopediastrum boryanum* was previously the only hydrodictyacean species with a published nuclear genome (Allen et al. 2024). The contiguity and conserved-gene completeness of the *T. caudatum* assembly provide a useful foundation for comparative studies of genome organization and evolution within the family.

Repetitive DNA varies considerably in composition and abundance among green algal genomes (Craig et al. 2021; Prochnik et al. 2010). Retrotransposons contributed substantially to the repetitive fraction of the *T. caudatum* genome, with LINEs accounting for a particularly large proportion of the assembly. Despite their similar genome sizes, *T. caudatum* and *Desmodesmus denticulatus* differ considerably in predicted gene number and structural characteristics (Li et al. 2026). These differences illustrate that comparable genome sizes need not correspond to similar gene repertoires or gene architectures within Sphaeropleales.

Functional enrichment of the genes detected only in *T. caudatum* in the four-species comparison highlighted sphingolipid metabolism, Arp2/3-mediated actin nucleation, and SCF-dependent protein degradation. Together, these functions implicate membrane lipid metabolism, cytoskeletal organization, and protein turnover among the processes represented in this gene set. Enrichment of KEGG pathways related to actin cytoskeleton regulation, autophagy, and endocytosis was consistent with this pattern. Pairwise comparisons additionally highlighted mitochondrial respiratory chain components, ribosomal functions, and GPI-anchor biosynthesis, showing that the functional composition of the identified gene sets depends on the species used for comparison. These candidate functions provide starting points for investigating the cellular biology of *T. caudatum*.

Comparisons at the order level showed that the sampled Sphaeropleales and Chlamydomonadales share most of their detected orthogroups, while each sampled group also contains orthogroups not detected in the other. The phylogenomic placement of *T. caudatum* as sister to *Pseudopediastrum boryanum* is consistent with their classification in Hydrodictyaceae. Considered together, the phylogeny and orthogroup analyses provide a comparative framework for examining gene repertoire differences within the family and across the wider Sphaeropleales.

In conclusion, the *T. caudatum* nuclear genome adds a new reference to the sparsely sampled Hydrodictyaceae. Its assembly and annotation, together with phylogenomic and gene family analyses, provide a foundation for investigating genome evolution, functional diversity, and the biological characteristics of this widespread freshwater green alga, including traits relevant to potential applications.

## Materials and Methods

### Algal strain, cultivation, and sequencing

*Tetraedron caudatum* SAG 23.81 was obtained from the Culture Collection of Algae at Göttingen University (SAG), Germany. Axenic cultures were grown in 3N-BBM + V medium in 1-L aerated culture vessels at 20 °C under a 14-h light/10-h dark photoperiod with white LED illumination (18 μmol photons m⁻² s⁻¹). Culture axenicity was monitored during scale-up and before nucleic acid extraction by sterility testing and phase contrast light microscopy

Algal cells were collected by centrifugation (450 *g*, 5 min), flash-frozen in liquid nitrogen, and stored at −80 °C before freeze-drying. Genomic DNA was isolated from freeze-dried material using a QIAGEN Genomic kit; DNA purity and concentration were measured with NanoDrop and Qubit, respectively. PCR-free DNA libraries with 300-500 bp inserts were prepared using the Illumina TruSeq DNA PCR-Free kit and sequenced on a NovaSeq 6000 platform (150-bp paired-end reads). Oxford Nanopore libraries were prepared using the Ligation Sequencing Kit (SQK-LSK109) and sequenced on a PromethION platform with R9.4.1 flow cells. Total RNA was extracted from freeze-dried algal cells using RNA-easy Isolation Reagent for transcriptome library preparation and sequencing.

### Genome assembly and quality assessment

Jellyfish v2.3.1 (Marçais and Kingsford 2011) was used to calculate the 31-mer frequency distribution of the short-read sequencing data. GenomeScope 2.0 (Ranallo-Benavidez et al. 2020) was then used to estimate genome size, heterozygosity, and repeat content with the ploidy parameter set to 1. ONT long reads were initially assembled using NextDenovo (Hu et al. 2024), and the assembly was polished with NextPolish (Hu et al. 2020) using Nanopore long reads and Illumina short reads to improve nucleotide-level accuracy. Redundant haplotypic sequences were identified and removed using purge_dups (Guan et al. 2020) to obtain the final assembly. Assembly completeness was assessed with BUSCO v5.8.3 (Manni et al. 2021) in genome mode using the chlorophyta_odb10 dataset. Nanopore long reads were aligned to the assembly using Minimap2 (Li 2018), and the alignments were sorted using SAMtools (Danecek et al. 2021). Sequencing depth was calculated with SOAPcoverage (https://github.com/aquaskyline/SOAPcoverage) and used to generate a GC-depth distribution plot.

### Identification and annotation of repetitive sequences

Repetitive elements were identified using complementary de novo and homology-based approaches. LTR_FINDER (Xu and Wang 2007) was used to identify putative long terminal repeat retrotransposons, RepeatModeler2 (Flynn et al. 2020) to construct a de novo repeat library, and RepeatMasker (Tarailo-Graovac and Chen 2009) to detect and classify repetitive sequences in the assembly. The genomic coverage and proportions of individual repeat classes were then summarized.

### Protein-coding gene prediction

Protein-coding genes were predicted with BRAKER4 (https://github.com/Gaius-Augustus/BRAKER4), integrating transcriptomic and homologous protein evidence with ab initio gene prediction.

Annotation completeness was assessed using BUSCO on the predicted protein sequences. The genome assembly and predicted proteome were evaluated in their respective BUSCO modes against the same lineage dataset.

### Functional annotation of protein-coding genes

Predicted proteins were searched against UniProtKB/Swiss-Prot (release 2024-10-02) using DIAMOND (Buchfink et al. 2021) with ‘--evalue 1e-5 --ultra-sensitive’. Protein domains and families were identified using InterProScan v5.75-106.0 (Jones et al. 2014), with GO terms retrieved using the ‘-goterms’ option. KEGG Orthology (KO) identifiers were assigned using KofamScan v1.3.0 (Aramaki et al. 2020); matches meeting the predefined score thresholds were retained for functional classification and pathway mapping.

### Phylogenetic analysis

Protein sequences from 27 representative green algal species, including *Tetraedron caudatum*, were clustered into orthogroups using OrthoFinder v3.1.5 (Emms et al. 2026).

Near-single-copy gene families were selected from hierarchical orthogroups (HOGs), allowing no more than one species to be missing from each family. Protein sequences were aligned with MAFFT (Katoh and Standley 2013) using ‘--localpair --maxiterate 1000’. Alignments were trimmed and concatenated, and a maximum-likelihood phylogeny was inferred with RAxML (Stamatakis 2014) using ‘-m PROTCATGTR -f a -N 500’. Branch support was evaluated with 500 rapid bootstrap replicates.

### Gene family expansion and contraction analysis

Gene family copy numbers for the 27 green algal species were obtained from OrthoFinder v3.1.5 orthogroup assignments. Ancestral gene family composition was reconstructed with COUNT (Csűös 2010) using the species tree and copy-number matrix under Wagner parsimony, with the gain penalty set to 1. Differences in inferred copy numbers between ancestral and descendant nodes were used to identify gains, losses, expansions, and contractions along each branch.

### Comparative analysis of orthogroup composition

Orthogroup composition was compared among *Tetraedron caudatum*, *Pseudopediastrum boryanum*, *Monoraphidium neglectum*, and *Desmodesmus denticulatus* based on OrthoFinder assignments. Pairwise comparisons were also performed between *T. caudatum* and each of the other three species.

To compare orthogroup composition between Sphaeropleales and Chlamydomonadales, five representative species were selected from each order. The Sphaeropleales included *Tetraedron caudatum*, *Pseudopediastrum boryanum*, *Monoraphidium neglectum*, *Desmodesmus denticulatus*, and *Chromochloris zofingiensis*, whereas the Chlamydomonadales included *Chlamydomonas reinhardtii*, *Chlamydomonas eustigma*, *Volvox carteri*, *Edaphochlamys debaryana*, and *Haematococcus lacustris*. Shared and exclusive orthogroups were identified based on their presence or absence within each comparison.

### GO and KEGG functional enrichment analyses

GO and KEGG enrichment analyses were performed on *T. caudatum* genes identified as relatively specific in the four-species and pairwise orthogroup comparisons. GO enrichment was assessed with EnrichPipeline using InterProScan-derived annotations for biological process (BP), cellular component (CC), and molecular function (MF). *T. caudatum* genes with GO annotations served as the background set. P values were adjusted for multiple testing using false discovery rate (FDR) correction.

For KEGG enrichment, genes were mapped to pathways using KofamScan-derived KO assignments. GO terms and KEGG pathways with FDR < 0.05 were considered significantly enriched; selected results were visualized as bubble plots.

## Data availability

The nuclear genome assembly of *Tetraedron caudatum* SAG 23.81 has been deposited in the CNGB Sequence Archive (CNSA) of the China National GeneBank DataBase (CNGBdb; https://db.cngb.org/) under assembly accession number CNA0774321 (project accession: CNP0010594; sample accession: CNS1638076).

